# Host dependencies for therapeutic *Pseudomonas aeruginosa* jumbo phages

**DOI:** 10.64898/2026.12.03.771216

**Authors:** Sriharshita Musunuri, Wearn-Xin Yee, Li Yuping, Ada Choudhry, Amy B. Banta, Jason M. Peters, Joseph Bondy-Denomy

**Affiliations:** Department of Microbiology and Immunology, University of California, San Francisco, San Francisco, CA 94143, USA; Biozentrum, University of Basel, Basel 4056, Switzerland; Center for Genomic Science Innovation, University of Wisconsin-Madison, Madison, WI, USA; Department of Medical Genetics, University of Wisconsin-Madison, Madison, WI, USA

## Abstract

Jumbo phages from the phiKZ-like family hold promise for antimicrobials due to their broad host range within *P. aeruginosa*. This study investigates the surface receptors and resistance evolution for model *P. aeruginosa* phage phiKZ and a closely related phage OMKO1 (*<u>o</u>pr<u>M</u>*-<u>k</u>nock <u>o</u>ut phage 1). OMKO1 in particular has been clinically prioritized due to its reported dependence on the OprM antibiotic efflux pump. Host genetic screens reveal that genes involved in type IV pilus and flagellar biosynthesis, along with various secondary factors like LPS, are required for phiKZ infection. Contrary to previous literature, drug efflux pump proteins did not emerge from independent genome-wide screens and targeted experiments revealed no dependence on OprM, MexAB, or homologous drug efflux pumps. Therefore OprM is not the primary receptor for OMKO1 or phiKZ. Phage-resistant mutants isolated under selection maintain antibiotic resistance but often lose or reduce twitching and swimming motility, and become resistant to other type IV pilus-specific phages. A type 2 secretion factor, XcpV, is also required for phage infection, likely due to a newly-identified role in flagellar and Type IV pilus function. Beyond cell-surface receptor mutations, a point mutation in protein chaperone GroEL blocks intracellular maturation of the proteinaceous phage nucleus assembled by this phage family. Therefore, OMKO1 resistance emerges readily and impacts the plaquing efficiency of unrelated phages, but does not rely on the OprM drug efflux pump under these conditions. These data highlight the difficulty in identifying truly receptor-orthogonal phages with desired evolutionary trade-offs for therapeutic applications.

## Introduction

Jumbo phages from the *Chimalliviridae* family are attractive candidates for phage therapy due to their unique capacity to form phage nuclei within their bacterial host to evade DNA-targeting defense systems such as CRISPR and RM ^1,2^. While numerous studies have elucidated aspects of the phage lifecycle post-injection, from formation of the early phage infection vesicle ^3–5^, to the assembly of the phage nucleus ^6,7^, the general host dependencies for jumbo phages remain poorly understood and in some cases, conflicting.

phiKZ infects *P. aeruginosa* and is a leading model jumbo phage from the *Chimalliviridae* family^8^. OMKO1, a closely related phage (94.4% nucleotide identity with phiKZ) was named as an outer-membrane-porin M (<u>O</u>pr<u>M</u>) <u>k</u>nock<u>o</u>ut dependent phage, and proposed to use OprM as its cell surface receptor (Fig. 1a) ^9^. Specifically, it was suggested that this phage does not replicate on a strain with a transposon inserted in the *oprM* gene. OprM is a component of an antibiotic efflux pump complex that is active in multidrug-resistant *P. aeruginosa* infections ^10^. Due to OMKO1’s putative reliance on this receptor, the authors proposed that this phage may be capable of exerting selection on its host to become increasingly sensitive to traditional antibiotics. This result has now been cited widely (>1,000 times) and used to justify theories around phage cocktail development ^11^, as well as clinical trials to treat *Pseudomonas* infections ^12,13^. While this is a compelling evolutionary theory for harnessing a phage-antibiotic trade-off, follow up studies have shown mixed results on what the true receptors required for infection are, whether antibiotic sensitization occurs, and what is causal for sensitization when it is observed ^14,15^.

**Figure 1:**
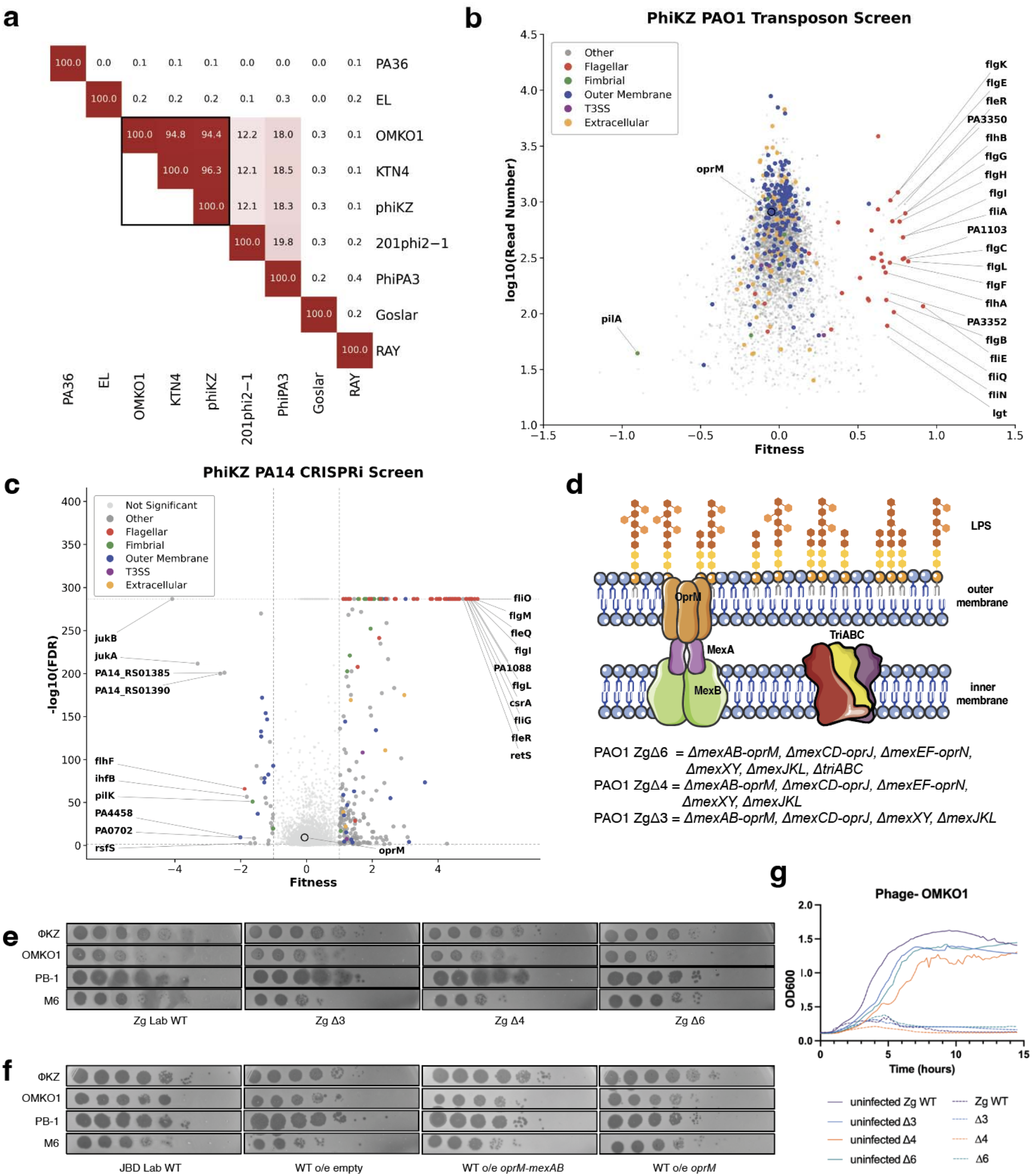
oprM is not a receptor for OMKO1 or phiKZ phage infection. a. Genetic identity between various jumbo phages targeting gram-negative bacterial species is displayed, with emphasis on extremely high identity between phage OMKO1 and phiKZ. b. Transposon mutagenesis screen in PAO1 constructed and used for identification of resistant mutants to phiKZ infection. Each dot represents a single transposon insertion into the PAO1 genome, and their associated fitness and read depth. Only genes localizing to various cell surface components, including the pilus, flagella, type 2 secretion system, and outer membrane proteins, are shown for clarity. c. CRISPRi screen in PA14 used for the identification of host genes that confer loss of phage replication when knocked down. Each dot represents the effect on fitness averaged across several guides for a single gene. d. Schematic showing the arrangement of OprM, MexA, and MexB within the outer membrane of P. aeruginosa. e. Plaque assays with 10-fold serial dilutions of 4 phages spotted: phiKZ, OMKO1, PB-1 (LPS binding phage), and M6 (pilus-binding phage) on bacterial lawns using OprM KO strains derived from Zgurskaya lab. f. Spot titration assays with the lab PAO1 WT strain, with arabinose-induced overexpression of an empty vector, OprM, and OprM-MexAB. g. Growth curve assays with liquid infection of OMKO1 at a single MOI of 10 for WT and OprM KO strains, showing no difference in susceptibility.

Here, we present genetic screens that were initially focused on the elucidation of the receptor and entry requirement for phage phiKZ. These screens predominantly implicated flagellar motility machinery as being required for infection. During the course of this work, we also investigated the *oprM* dependence of OMKO1 and phiKZ, but could not reproduce previous results that demonstrated that OMKO1 fails to plaque on an *oprM* mutant. These data suggest that OprM is not the OMKO1 receptor, despite its name and what has been previously concluded. Instead, phiKZ and OMKO1 resistance largely maps to cell motility proteins such as components of the flagellum and Type IV pilus, LPS, type 2 secretion, and the GroEL molecular chaperone, pointing to new mechanisms of resistance with implications for the therapeutic application of jumbo phages.

## Results

### Phage phiKZ relies on host flagellar machinery

To comprehensively identify the cell-surface receptors and other host factors required during phiKZ infection, as a model *Chimalliviridae* phage, we conducted a host TnSeq screen in phage-sensitive strain PAO1. Mutants with disruptions to bacterial receptors necessary for infection were expected to become resistant to infection, and thus have increased fitness scores. From this screen, the top hits were almost entirely flagellar components (Fig. 1b). Interestingly, our experiments did not reveal any dependence of phiKZ on *oprM* for infection of the model host strain PAO1. The dependence on the flagellum is consistent with previous studies demonstrating that phiKZ infection typically starts at the poles, implying the use of a polar cell surface receptor before migrating to the center ^6,16,17^. A number of phiKZ-related jumbo phages have also been shown to require the flagellum ^18–20^ and also depend to some extent on the type IV pilus ^21,22^.

These results closely match our previous TnSeq screen in PA14, a more virulent strain of *P. aeruginosa* ^23,24^, which also revealed that insertions in many different flagellar genes increased cell fitness during infection and that a *fliF* insertion blocked phage adsorption ^24^. PA14 harbors a defense system called jumbo phage killer (Juk) that confers resistance to jumbo phage infection at low MOIs by targeting the early phage infection vesicle, but is overcome at MOI > 10. During high MOI infection of selected strains from an arrayed PA14 transposon (Tn) library, we observed that insertions in genes encoding efflux pump proteins such as *oprD* and *oprM* do not abolish phage entry and replication, while Tn insertions in flagellar components such as *fliG, flgL, flgK, flhA, fliJ, fliC, flhB* and *fliD* completely abolish phage replication (Supplementary Figure 1). The panel of individual mutants surveyed also included Tn insertions across the type IV pilus machinery (*pilP, pilT, pilM, pilQ, pilC, pilB, pilE*); of these, only *pilE*, encoding a minor pilin, appeared to prevent phage replication (Supplementary Figure 1b).

### CRISPRi screen shows dependency on flagellum and LPS

To more comprehensively profile host dependencies in the PA14 background, we conducted a genome-wide CRISPRi screen that revealed similar dependency on the flagellum, and no dependency on efflux pump genes (Fig. 1c). The non-flagellar hits from both the transposon screen in PAO1 and the CRISPRi screen in PA14 included: several biosynthetic enzymes (responsible for histidine, proline, membrane lipid, and peptidoglycan), as well as a stabilizing component of the cytochrome c oxidase complex, and the helicase subunit of homologous recombination machinery (Fig. 1 b,c). Many genes involved in LPS biosynthesis also emerged, including *waaA*, *wzz2*, and *hldE*. More specifically, WaaA is a glycosyltransferase that attaches the first KDO sugars to lipid A and forms its core ^25^, HldE builds the ADP-heptose used for the next layer of the LPS core ^26^, and Wzz2 determines the length of the O-antigen chain ^27^. Deletion of *wzz2* in particular abolishes phiKZ and OMKO1 plaquing (Supplementary Figure 2). The positive effect on host fitness when these genes are disrupted suggests that the core components of lipopolysaccharides and the O-antigen are additional receptors required for phage entry. This aligns with a recent finding from our lab, that deletion of *wapR*, responsible for the addition of L-rhamnose to the core structure, results in complete resistance to closely-related jumbo phages (KTN4, phiKZ, and OMKO1) ^28^. As expected, the CRISPRi screen in PA14 revealed that knockdown of *jukA* or *jukB*, which constitute the jumbo phage killer defense system, dramatically decreases cellular fitness during infection^24^. Interestingly, knockdown of two gene neighbors of *jukA*-B, one of which appears to be a *jukA* homolog, also decreased cell fitness during infection. Again, no dependence on OprM, or any other known efflux pump, was observed in the genome-wide CRISPRi screen, despite the close identity between phiKZ and OMKO1. Together, these screens implicate multiple host factors, including the flagellum, and LPS, in being required for efficient initiation of phiKZ infection.

### OprM knockout strains remain susceptible to OMKO1

Given the close relationship between phiKZ and OMKO1 we were hopeful that a difference in receptor dependence (i.e. OMKO1 being OprM-dependent and phiKZ being OprM-independent) would lead us to distal tail proteins that are causal for direct OprM-binding protein in OMKO1. However, in testing the sensitivity of PA14 *oprM* Tn insertion mutants to OMKO1, we found that this strain is sensitive to both OMKO1 and phiKZ (Supplementary Figure 1a). These data suggest that this outer membrane protein may not influence OMKO1 infection dynamics, at least in strain PA14.

We next directly queried OprM’s role in the phage sensitive strain PAO1, using knockout strains previously generated in a study focused on this family of efflux pumps ^29^. Three strains were used, all of which were lacking *oprM*, as well as different combinations of deletions in homologs *oprN* and *oprJ* and their corresponding inner membrane scaffolds, *mexAB*, *mexCD*, *mexEF*, *mexXY*, or *mexJKL* (Fig. 1d). We repeated whole genome sequencing of these strains to confirm that the genotypes were accurate as reported ^29^. All Δ*oprM* strains lysed during phage infection at equivalent rates to the WT strain and all uninfected strains grew at near identical rates. Spot titration plaque assays of OMKO1 and phiKZ, as well as PB-1 (an LPS-dependent phage^30^), and M6 (a pilus dependent phage^31^), showed no difference in plaque formation between WT and all three strains missing OprM (Fig. 1e). While there was no phenotype here to complement genetically, we hypothesized that arabinose-induced overexpression of a receptor protein at the bacterial cell surface could result in more efficient phage infection, which could be measured by a corresponding increase in efficiency of plating. Overexpression of either OprM alone or the entire membrane-spanning MexAB-OprM complex also did not impact the plating efficiency of OMKO1 or phiKZ as compared with the empty vector (Fig. 1f). Growth curve assays confirmed no dependence on OprM with regards to phage infection in liquid culture as well (Fig. 1g). Together, these data demonstrate that OprM is not the receptor for OMKO1 or phiKZ.

### Phage OMKO1 and phiKZ rely on the flagellar and type IV pilus components

Although the screens executed above did not implicate OprM, what has not yet been addressed is what a high burden of OMKO1 may select for in a population and whether the selected mutants will have altered antibiotic sensitivity. We therefore selected for PAO1 strains that resist OMKO1 infection. Strains OR1-OR5 (<u>O</u>MKO1-<u>R</u>esistant) were isolated by streaking out single colonies from a high MOI liquid infection where bacteria continued to grow after 15 hours. Strains OR6-OR20 were isolated by introducing a mixture of overnight WT bacterial culture and phage to top agar, and incubating the plate overnight to isolate monoclonal populations of bacteria that grew despite the high phage burden on the plate. These colonies were then picked individually and phage resistance to OMKO1 confirmed with a plaque assay (Fig. 2a). Notably, every OMKO1-resistant mutant also resisted phiKZ, but each strain showed variable sensitivity to the other type IV pilus-binding and non-nucleus forming phages. Resistance to OMKO1 in selected OR strains was also confirmed by liquid infection (Fig. 2b).

**Figure 2:**
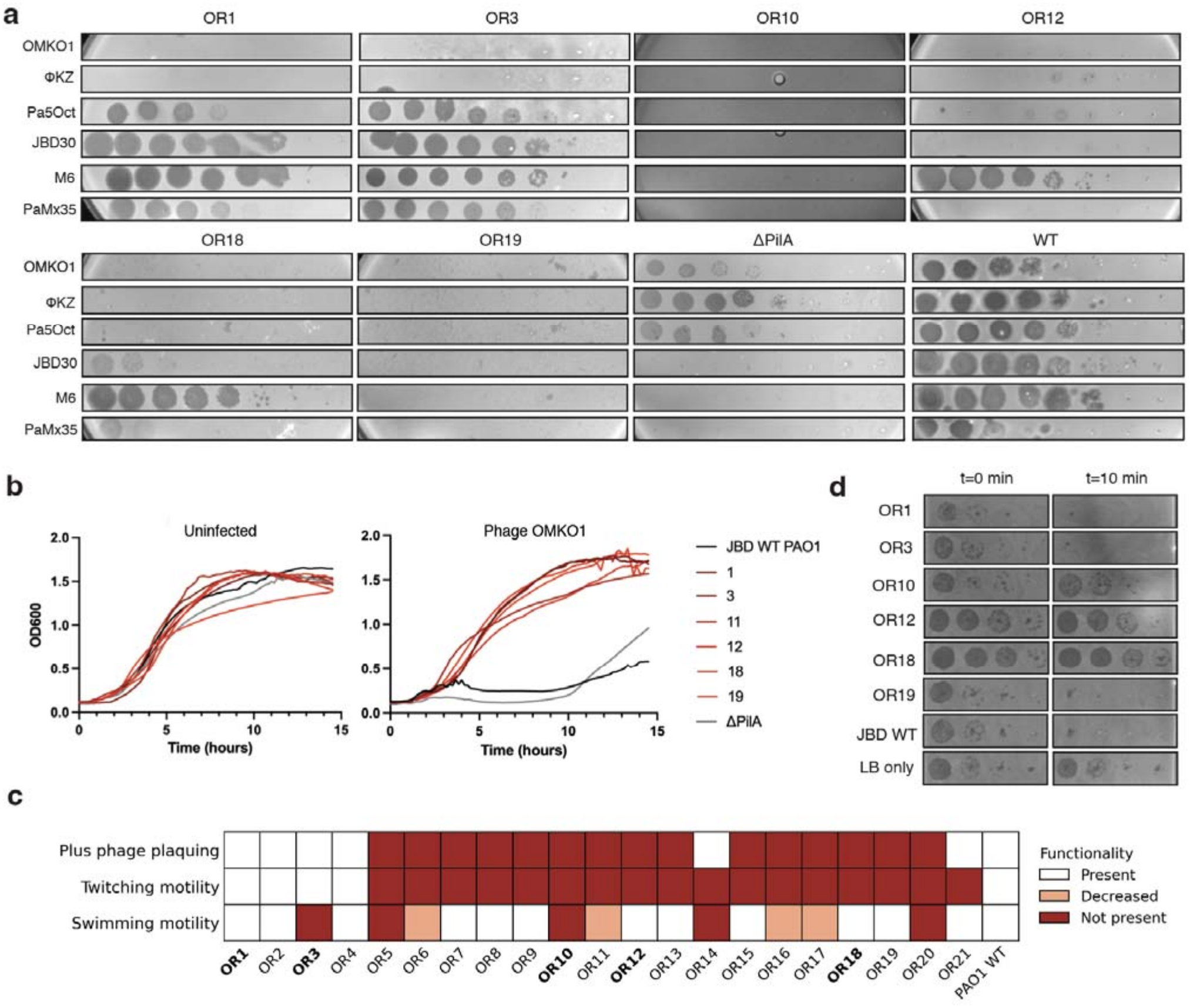
OMKO1 resistant mutants exhibit varying functional phenotypes. a. Spot titration assays of a panel of 3 jumbo phages (OMKO1, PA5Oct, phiKZ) and 3 pilus-dependent phages (JBD30, M6, and PaMx35) on WT PAO1, as well as 6 selected OMKO1-resistant (OR) mutants, and a *pilA* KO strain. b. Growth curve assays in the presence of no phage, OMKO1 and phiKZ with six selected OR strains, and *pilA* KO strain. c. Results of pilus-dependent M6 phage plaquing, twitching motility and swimming motility are summarized for all 20 OR strains that were isolated. d. Adsorption assays showing remaining phage titer at timepoints 0 min and 10 min post-infection. OR1, 3, and 19 show ability to support phage binding, while OR10, 12, and 18 demonstrate loss of phage binding.

Given the previous implication of type IV pilus and flagellar structures, OMKO1-resistant strains were assayed for twitching and swimming motility phenotypes. 17 out of 20 isolated resistant mutants lost twitching motility, suggesting that some aspect of the type IV pilus facilitates phiKZ and OMKO1 entry (Figure 2c)^15^. Surprisingly, despite the flagellum requirement for phage entry shown previously in this report, swimming motility is often retained or only partially decreased in most selected resistant strains. This suggests that perhaps pilus-mediated resistance evolves more readily under these conditions, or that flagellum defects lead to stronger fitness tradeoffs.

Six of the 20 resistant strains with varying twitching and swimming phenotypes were also selected for further characterization by whole genome sequencing. OR12, OR18 and OR19 all carry different mutations in different components of the pilus and/or flagella (Supplementary Figure 3). All 3 strains also lost twitching motility completely but retained swimming motility to some extent (Fig. 2c). Interestingly, both OR12 and OR18 carry the same frameshift mutation in *pilJ*, but approximately 30% of the sequenced mutants within the picked colonies also carry mutations in *fliR* and *flhA*, respectively (Supplementary Figure 3). This is also consistent with both strains retaining some level of swimming motility. Expression of the corresponding wild-type flagellar genes in OR12 and OR18 did not restore jumbo phage plaquing, suggesting that disruption of the type IV pilus, or a combination of pilus and flagellar defects, underlies resistance in these strains (Supplementary Figure 4).

OR19 possessed a partial deletion of the *pilA* open reading frame in addition to 13 bp upstream. No other mutations were detected in the OR19 genome. To test if *pilA* loss is sufficient to evade phage infection, we tested a *pilA* clean deletion mutant, which surprisingly remained susceptible to OMKO1 in liquid (Fig. 2b) and OMKO1/phiKZ in solid media (Fig. 2a). The OR19 result therefore suggests that the isolated deletion interferes with transcription of additional pilus components beyond *pilA*. Additionally, OR10, OR12, and OR18 yielded loss of phage adsorption, but the OR19 mutant remains susceptible to phage adsorption (Fig. 2d). Altogether, these results remain consistent with the type IV pilus machinery facilitating but not being strictly necessary for phage entry.

In an attempt to determine whether phiKZ and OMKO1 share the same flagellar dependency, we obtained WT, *fliC* knockout, or *fliC* knockouts carrying chimeric versions of FliC from the Sundberg lab ^32^. These chimeric FliC variants were generated by swapping FliC domains from the *P. aeruginosa* PAK strain into the PAO1 sequence. Surprisingly, phiKZ still forms plaques, although at reduced efficiency, on a clean deletion of *fliC* from PAO1, while OMKO1 makes no plaques (Fig. 3b). Plaquing of OMKO1 on the ΔfliC strain is restored when complemented with WT FliC or with a chimeric version, while phiKZ gains plaquing efficiency across all strains over-expressing a FliC protein. This suggests that OMKO1 may have a more stringent dependency on the flagellum as a receptor, while phiKZ is able to make use of alternative receptors beyond FliC, potentially by harboring tail fibers with expanded or varied specificity. Altogether, these data reveal diverging structural host dependencies in *P. aeruginosa*, even when the phages are nearly identical.

**Figure 3:**
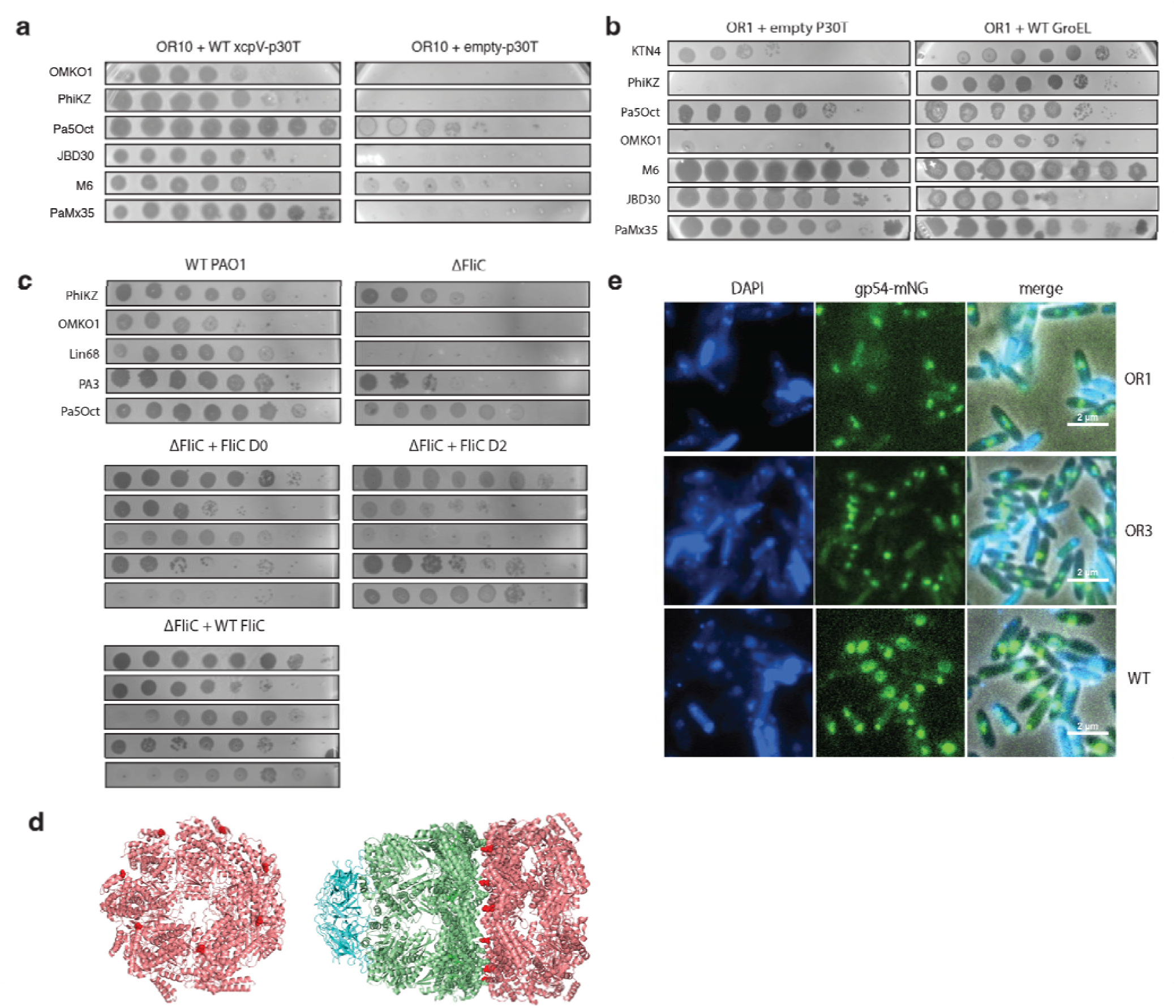
OMKO1 phage replication depends on the GroEL chaperonin. **a.** Ten-fold serial dilution spot assays of jumbo phages on lawns of OR10 carrying either empty pHERD30T (right) or pHERD30T-*xcpV* WT (left), induced with 0.1% L-arabinose. Complementation with wild-type *xcpV* restores plaquing of the phiKZ-like nucleus-forming phages KTN4, phiKZ and OMKO1, as well as all pilus dependent phages. **b.** Spot titration assays of jumbo phages on PAO1 strains missing FliC, or complemented with a chimeric version of FliC containing transplanted domains derived from *Pseudomonas* strain PAK demonstrate that phiKZ and OMKO1 rely on differing components of the flagellar apparatus. **c.** Ten-fold serial dilution spot assays of known pilus-binding phages and jumbo phages on lawns of OR1 carrying either empty pHERD30T (left) or pHERD30T-*groEL* WT (right), induced with 0.1% L-arabinose. Complementation with wild-type GroEL restores plaquing of the phiKZ-like nucleus-forming phages KTN4, phiKZ and OMKO1. **d.** AlphaFold3 model of the *P. aeruginosa* GroEL–GroES complex, shown in top-down view of one heptameric ring (left) and side view of the full assembly (right). E461 residues are highlighted in red. **e.** Epifluorescence microscopy of OR1 (top) and WT PAO1 (bottom) infected with phiKZ at MOI 10 and imaged at 30 min post-infection. DAPI (blue) marks DNA, gp54-mNeonGreen (green) marks the phage nuclear shell protein; merge includes phase contrast. Mature, round nuclear shells form in WT, whereas gp54-mNG in OR1 remains as small, irregular foci.

### A type 2 secretion protein plays an important role in phage entry

Whole genome sequencing revealed that OR10 carries a point mutation in *xcpV*, which is a general secretion pathway protein localized in the cytoplasmic membrane and part of the type 2 secretion system of *P. aeruginosa* ^33^. Complementation of this mutant strain in *trans* with WT *xcpV*-phERD30T yielded restoration of jumbo phage plaquing suggesting that it is required for phage susceptibility (Fig. 3a). *xcpV* is thought to play a role in transporting proteins from the periplasm across the outer membrane, and is dependent on *pilD*, a prepilin peptidase that cleaves and matures both structural subunits of the type IV pilus and the pseudopilin proteins of T2SS ^34^. OR10 lacks both twitching and swimming motility, both of which are restored upon *xcpV* complementation (Fig. 3a). Thus, we hypothesize that *xcpV* plays a newly uncovered and vital role in assembly of the flagellum and type IV pilus.

### The phage nuclear shell fails to assemble in a GroEL E461D host

Strains OR1 and OR3 exhibited a single missense mutation (E461D) in the *groEL* gene. This GroEL dependence is shared between OMKO1 and phiKZ but other phages (PA5Oct, JBD30, M6, or PaMx35) maintained complete plaquing. OR1 and OR3 maintained swimming and twitching motility, suggesting that receptor dysfunction was not the reason for phage failure (Fig. 2c). Complementation of OR1 with wild-type *groEL* in trans restored plaquing of the nucleus-forming phages, confirming that the E461D substitution is causal for resistance (Fig. 3c). Interestingly, E461 in *E. coli* GroEL lies at the inter-ring interface, and substitution at this position (E461K) disrupts allosteric communication between rings and renders the chaperonin temperature-sensitive . The equivalent residue also sits at the inter-ring interface in our structural model of the *P. aeruginosa* GroEL–GroES complex (Fig. 3d). *groEL* was named for its role in the capsid assembly of lambda phage ^35^; later studies have shown that GroEL also facilitates T4 capsid assembly ^36^. To query how a GroEL mutation limits phage replication, we followed assembly of the phage nucleus directly using a fluorescently tagged shell protein, gp54-mNeonGreen in infected WT and OR1 cells (Fig. 3e). In infected wild-type PAO1, gp54-mNG coalesced into the large, round, DAPI-associated compartments characteristic of a mature phage nucleus, with essentially every infected cell producing a single such structure. In OR1, by contrast, gp54-mNG was expressed and formed discrete foci, but these remained small and dim compared to the nuclei in WT infections. Given that failed capsid assembly would not be expected to halt nuclear growth, this suggests that *groEL* is likely required for an earlier stage in the jumbo phage replication cycle ^37^.

### OMKO1 resistance does not confer antibiotic sensitization

The central therapeutic rationale for OMKO1 is that resistance to the phage should come at the cost of abrogated efflux pump function and therefore restore sensitivity to antibiotics exported by MexAB-OprM ^9,38,39^. Having established that OprM is dispensable for infection, we predicted that mutants evolved to resist OMKO1 would show no systematic shift toward antibiotic sensitivity. We therefore determined the MIC of each resistant isolate against three antibiotics spanning distinct efflux specificities: ceftazidime and ciprofloxacin, both substrates of MexAB-OprM, and erythromycin, a macrolide that is poorly active against *P. aeruginosa* in large part because of efflux ^9,38,39^ (Fig. 4a).

**Figure 4:**
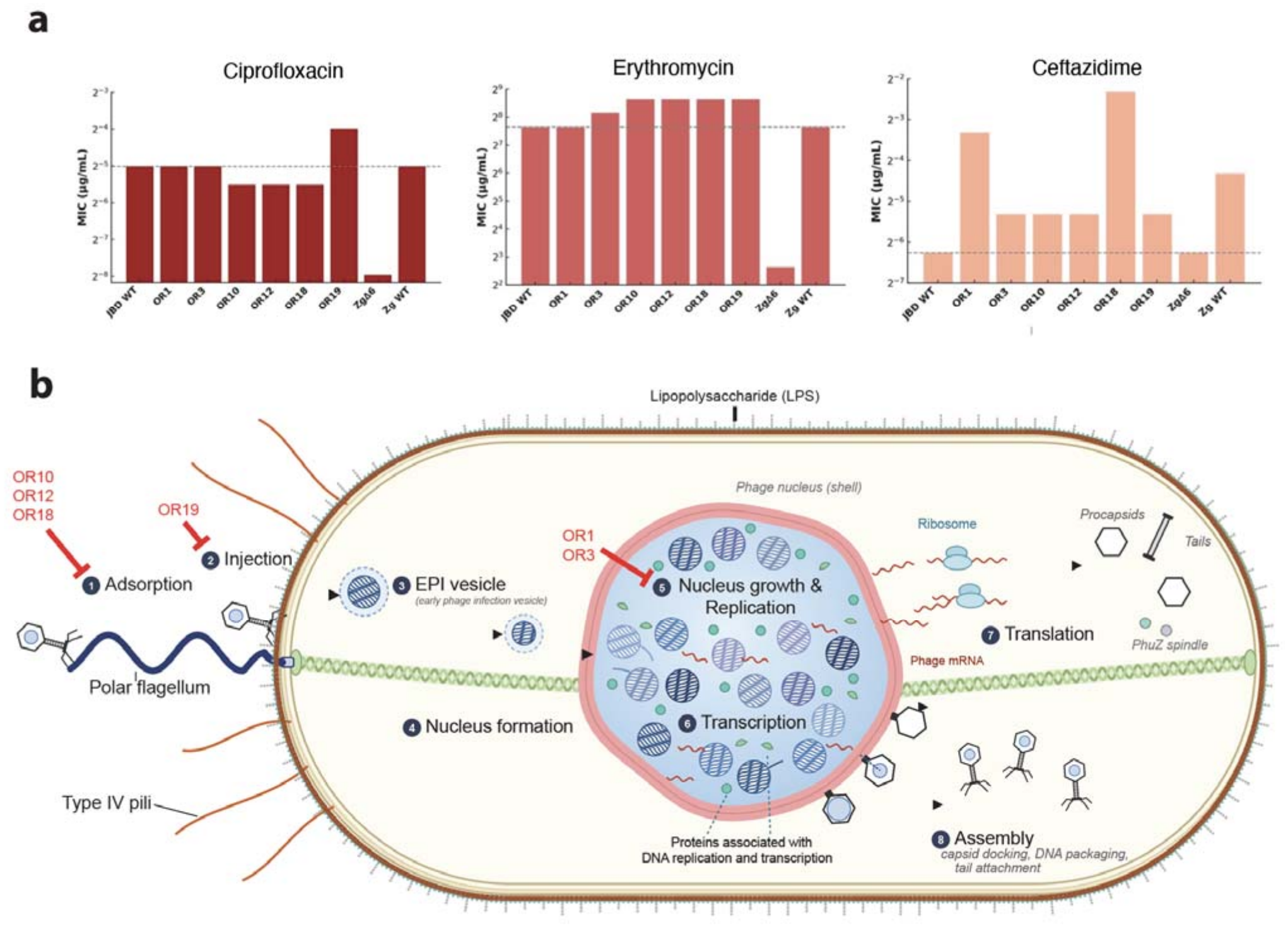
OMKO1 resistance does not select for antibiotic sensitivity. a. Minimum inhibitory concentration for each strain in the presence of 3 different antibiotics (ceftazidime, ciprofloxacin, and erythromycin) are shown in μg/mL. In parentheses, the log2 fold change with respect to the JBD lab WT PAO1 MIC for a given antibiotic is summarized. Negative values correspond to increased sensitivity, while positive values correspond to increased resistance. b. Summary figure representing all the host dependencies discovered in this study of nucleus-forming jumbo phages.

Consistent with this prediction, almost all OR strains retained MICs within 2-fold relative to WT PAO1 for any of the three antibiotics. Notably, the GroEL E461D isolates that maintain motility and in which phage infection fails after entry, likewise showed no significant change in MIC. These data argue that OMKO1 does not steer *P. aeruginosa* toward antibiotic sensitivity under the selection regimes we tested. Moreover, the absence of receptor activity for OprM suggests that where sensitization has been reported following OMKO1 challenge, it is unlikely to be explained by direct selection against OprM. We note that our selections were performed in LB *in vitro* and over short timescales, and do not reproduce the within-host selective pressures of a clinical infection; the absence of sensitization here does not exclude its occurrence in other contexts, but it does call into question the mechanistic justification that has been advanced for it.

## Discussion

OMKO1 occupies an unusual position in phage therapy: a single reported receptor dependence has been used to justify cocktail design strategies ^11^, compassionate-use treatment of an infected aortic graft^12^, and an inhaled phage trial in cystic fibrosis^13^. Although this phage may well be a potent therapeutic, here we use multiple approaches to demonstrate that OprM is not required for OMKO1 or phiKZ entry and is thus misnamed. The initial report rested on a single transposon insertion mutant, and transposon insertions can carry polar effects on downstream genes, secondary mutations acquired during library construction, or background changes in surface architecture that are not attributable to the disrupted gene itself. Additionally, the original report did not mention confirmation of the Tn insertion location, nor was complementation presented. This suggests that the evolutionary trap in which escape from the phage costs the cell its efflux capacity may not hold true. Our MIC measurements across evolved resistant isolates show no systematic movement toward antibiotic sensitivity, and the mutations we recover offer no mechanism by which such sensitization would occur. This distinction matters, because a trade-off that arises incidentally is not one that can be relied upon when designing a cocktail or a treatment course.

Resistance to OMKO1 is not without consequences that could impact *in vivo* fitness. Nearly all of our resistant isolates lost twitching motility, and the type IV pilus is itself a major virulence determinant in *P. aeruginosa*, required for surface attachment, biofilm initiation, and host cell adhesion ^40,41^. An evolutionary trade-off associated with evolved OMKO1 resistance may therefore be real but misidentified: not sensitization to antibiotics, but attenuation of virulence.

The loss of flagellar or type IV pilus activity during phage selection also creates a liability for cocktail design. The large majority of our OMKO1-resistant isolates also lost the ability to support plaquing of M6, an unrelated, non-nucleus-forming, pilus-binding phage. Therefore, OMKO1 selection removes sensitivity to a whole class of therapeutic candidates that would, on the basis of morphology, genome size, and taxonomy, have been judged orthogonal. Receptor orthogonality, not phylogenetic distance, is what determines whether a cocktail is robust to sequential escape, and our data suggest that receptor orthogonality is considerably rarer among *P. aeruginosa* phages than cocktail design frameworks assume. Screening candidate cocktail members against a panel of escape mutants raised on each member, rather than relying on taxonomic diversity, would be a more reliable practice.

Finally, our selections uncovered a form of resistance that is neither immune nor receptor-mediated. The GroEL E461D substitution leaves both pili and flagella intact, permits phage entry, and arrests infection at the phage nucleus. GroEL is essential and deeply conserved (Supplementary Figure 5), and E461 has been implicated in inter-ring allosteric signaling in *E. coli* GroEL ^42^; a conservative glutamate-to-aspartate change at this position is tolerated by the host yet sufficient to block a 280 kb phage. The specificity is informative: the mutation restricts OMKO1 and phiKZ, which build a proteinaceous nucleus, but not other phages. We suggest that one or more phage proteins required for nucleus assembly and/or functionalization depends on host GroEL for folding.

In summary, unbiased genetic screens reveal a clear signature that the flagellar apparatus is important for phiKZ infection. Separately, within a single selection experiment with OMKO1, we recovered host requirements at three levels: a surface appendage(s) required for adsorption, a secretion pathway required for the assembly of that appendage, and a cytoplasmic chaperonin required after entry (Fig. 4b). Therefore, in addition to obvious host dependencies (i.e. energy, nucleotides, ribosomes), we uncover these additional host dependencies of nucleus-forming jumbo phages that can be modified under selection. For therapy, this means that the relevant question about a candidate phage is not only what it binds, but how many ways a patient’s bacterial population can stop it.

## STAR Methods

### Bacterial strains, phages, and plasmids

The key resources table includes all bacterial and phage strains used in this study. Bacterial strains were cultured in lysogeny broth (LB) at 37 °C with aeration at 175 rpm. *P. aeruginosa* plasmids were maintained by 50 µg ml^−1^ Gentamicin (15 µg ml^−1^ for *E. coli*). Bacteria were plated on LB agar, with 10 mM MgSO included for phage assays. When applicable, pHERD30T gene expression was induced with 0.1% L-arabinose. Cloning plasmids were transformed into DH5α competent cells and selected on 25 µg ml−1 gentamicin.

High titer lysates were generated by infecting PAO1 overnight in LB 10 mM MgSO₄, with appropriate antibiotics and inducers at 37 °C (or the restrictive temperature). The supernatant was collected and treated with 5% volume chloroform, shaken gently for 10 min, and spun down for 5 min at max speed to remove cell debris. The final phage lysate was stored with 5% volume chloroform.

Plaque assays were conducted by mixing 10 µL phage with 150 µL PAO1 overnight culture and 3 mL 0.4% top agar supplemented with 10 mM MgSO , poured onto an LB agar plate containing 10 mM MgSO , and any necessary inducers and antibiotics, and grown for 15-16 h overnight at 30 °C.

### Growth curve assays

Overnight cultures of the indicated strains were diluted 1:100 into fresh LB supplemented with 10 mM MgSO₄ (plus antibiotics and inducers where appropriate) and grown to early exponential phase (OD₆₀₀≈0.3). Cultures were then diluted to a starting OD₆₀₀ of 0.03 and dispensed into 96-well flat-bottom plates at 150 µL per well. Phage was added at the multiplicities of infection indicated in each figure (MOI 1 and MOI 10 unless otherwise stated), with phage buffer added to uninfected control wells. Plates were incubated at 37 °C with continuous shaking in a H1 synergy plate reader, and OD□□□ was recorded every 5 min for 16 h. All growth curves represent n=2 biological replicates, each with n=2 technical replicates; curves show the mean.

To summarize susceptibility across strains and MOIs, the area under the growth curve (AUC) was calculated for each well. Blank-corrected OD□□□ readings (median of wells containing medium alone subtracted from every reading) were integrated over a fixed window of 0 to 12 h using the trapezoidal rule, implemented in Python 3.x with numpy.trapz. AUC values for infected wells were normalized to the mean AUC of the corresponding uninfected control of the same strain on the same plate, yielding a relative AUC between 0 (complete lysis) and 1 (growth indistinguishable from uninfected). Normalized AUCs were compared across strains by a Student’s t-test, with significance thresholds as indicated in the figure legends.

### Microscopy of jumbo phage infection

Overnight cultures were diluted 1:100 in LB 10 mM MgSO₄ and grown to OD₆₀₀ ≈ 0.3. Cells were infected with the indicated phage at an MOI of 10 and incubated at 37 °C. At 30 minutes post infection, 2 µL of culture was spotted onto a 1% agarose pad prepared with LB and containing 1 µg mL⁻¹ DAPI to stain the nucleoid and phage DNA. Pads were mounted on glass-bottom dishes and imaged on an inverted epifluorescence microscope (Ti2-E; Nikon) with the Perfect Focus System and a Photometrics Prime 95B 25-mm camera, 200 ms exposure for cell recognition, blue (DAPI, 200 ms exposure for phage DNA; TMA-DPH, 500 ms exposure), green (mNeonGreen, 5 s long exposure for gp54-mNeonGreen) and red (FM4-64, 200ms exposure; sfCherry2, 500ms exposure). Images were acquired and processed in Nikon Elements AR software and analyzed with Fiji/ImageJ (2.0.0-rc-69/1.53h) ^43^. Identical acquisition and display settings were applied across all strains within an experiment. Phage nucleus formation was scored as the appearance of a discrete, central DAPI-stained focus and/or the appearance of an mNG-stained ring at the center, and at least 50 cells were scored per strain per timepoint across 2 biological replicates.

AlphaFold3 and structural modeling analysis

Protein structures were predicted using AlphaFold3 ^44^. Model confidence was assessed using pLDDT scores, predicted aligned error (PAE) plots, and ipTM scores. Structures were visualized and analyzed using PyMOL ^45^. Sequence alignments were generated using Clustal Omega (1.2.3) ^46^. Conservation scores were calculated based on amino acid sequence identity and mapped onto structural models using PyMOL.

### Transposon sequencing

#### Construction of PA14 Tn mutant library

Transposon (Tn) insertion mutants were produced by mating PA14 with *E. coli* SM10λpir harboring the suicide vector pBTK3039 ^47^. The mini-transposon pBTK30 serves as a suicide delivery vector (ori R6K) carrying a mariner C9 transposase, an origin of transfer (oriT RK2), and a β-lactamase gene (bla) that confers ampicillin resistance. The 1.5 kilobase transposable element sits between 28 base pair inverted repeats and includes an *aacC1* gene (conferring gentamicin resistance) oriented so that it is transcribed toward a transcriptional and translational terminator. PA14 cells that had been successfully conjugated were selected on VBMM agar supplemented with 50 μg/ml gentamicin. These selected PA14 cells harbor Tn insertions at random genomic locations. Approximately 200,000 mutant colonies were gathered and combined into a single pool. This pooled PA14 Tn mutant library was divided into aliquots and kept at −80 °C at a concentration of 10¹⁰ cells/ml.

#### Phage treatment

Roughly 10⁹ PA14 Tn mutant cells (∼10,000 cells per mutant) were taken out of −80 °C storage, diluted 30-fold into fresh LB medium containing 50 μg/ml gentamicin and 10 mM MgSO₄, and allowed to recover at 37 °C and 300 rpm for 2 hours. Five 100 μl replicates were drawn from the recovered mutant library: one replicate received phiKZ at MOI 5 as the MOI5 infection sample, two received SM buffer as non-infection controls, and two were taken as time 0 samples. The remaining recovered mutant library was diluted three-fold using the same medium. From this diluted library, four 100 μl replicates were drawn, with two replicates receiving phiKZ at MOI 30 as the MOI 30 infection samples and the other two receiving SM buffer as the matching non-infection controls. The infection samples and non-infection controls were then grown right away at 37 °C and 300 rpm in a 96-well plate while their OD₆₀₀ values were tracked. Cells were harvested by centrifugation following roughly 5 hours of treatment.

#### Genome extraction and library preparation

Genome extraction was performed with the Qiagen DNeasy UltraClean Microbial Kit. Around 1 μg of genomic DNA from each sample was used to build the sequencing library with the NEB Illumina Library Prep Kit. Custom primers bearing unique multiplexing tags and multiplexing indices were designed and applied for adaptor ligation and library amplification. Primer YL001 was annealed to YL002, YL003, YL004, or YL005 and served as the adaptor during the adaptor ligation step. The downstream transposon junctions were amplified via a two-step PCR protocol in which the second step was a nested PCR reaction aimed at lowering nonspecific PCR amplification.

#### Sequencing and analysis

DNA libraries were sequenced on Illumina next-seq technology, yielding more than 2 million reads per sample. The sequencing data were trimmed with the software Cutadapt^48^ and mapped to the reference genome (NC002516.2) with Bowtie^49^. Transposon junctions were extracted, and the read count for each transposon junction was tallied. Working under the assumption that transposon insertions located within a single gene produced comparable phenotypes, we grouped mutations falling in the same gene as one mutant group, which we refer to as a “mutant” from this point onward. Of note, our analysis included only mutants whose Tn insertions fell within coding regions.

We then assessed the role of bacterial genes in phiKZ infection by contrasting mutant frequency with and without phiKZ infection and determining fitness with the equation: s = ln (‘MutantFreq_W/_phiKZ’ / ‘MutantFreq_W/O_phiKZ’). When a gene contributes to phiKZ resistance, knocking it out should render the bacteria more vulnerable to phiKZ infection, producing a reduced mutant frequency when phiKZ infection is present and therefore yielding a negative fitness value.

The majority of mutants had no effect on phiKZ resistance/sensitivity and showed a fitness centered near 0. The fitness distribution of these neutral mutants is approximately Gaussian, with mutants having low read counts contributing disproportionately to the left and right tails of that Gaussian distribution. Mutants lying beyond the Gaussian distribution are likely “non-neutral” mutants that influence phiKZ infection.

#### Calling and verification of candidate genes

Our data analysis applied two filters to identify candidate host genes. First, genes showing low read counts across every tested condition (9 conditions altogether, counting the non-infected controls) are probably essential genes whose loss causes cell death. After excluding genes with read counts below 4000 across all conditions, 4458 genes remained, a figure close to the 4469 non-essential genes identified in the curated PA14 mutant library^50^. Second, the library was exposed to phiKZ at MOI30 and MOI5, with the MOI30 treatment producing strong killing of PA14 wild-type cells. We discarded strains with fitness greater than −1.1 at MOI 30 (p-value 0.05) as a strict cutoff and fitness greater than −0.6 at MOI5 as a loose cutoff (p-value = 0.21). After both filters were applied, 10 candidate genes remained, 9 of which, including *jukA* and *jukB*, were present in the arrayed PA14 Tn mutant library.

### CRISPRi screening

#### IPTG-inducible P. aeruginosa CRISPRi system construction and characterization

An IPTG-inducible, chromosomally integrated CRISPRi system for *P. aeruginosa* was adapted from previously described Mobile-CRISPRi systems^51–53^. The sgRNA was expressed from a constitutive *trc*-derived promoter and a codon-optimized dCas9 from an IPTG-inducible synthetic promoter^54^. Knockdown strains were generated by conjugal transfer of a Tn7 transposon carrying the CRISPRi system from *E. coli* donors into *P. aeruginosa*, selecting for chromosomal integration on gentamicin. Strains carrying the system showed no growth defect relative to WT with or without 1 mM IPTG ^28^. Knockdown efficiency was ∼10-fold, measured after induction using a transposon-encoded sfGFP reporter and a guide targeting it, with fluorescence normalized to cell density.

#### P. aeruginosa genome-scale CRISPRi library construction

A library of 30,934 guides (perfect-match guides for full knockdown of each gene, mismatch guides giving partial knockdown of essential genes, and ∼1000 non-targeting controls) was designed with custom Python scripts^54,55^. Guides targeted the *P. aeruginosa* PA14 genome, with essential genes defined by the *Pseudomonas* core essential genome of Poulsen et al.^56^. The library was assembled by amplifying sgRNA spacer sequences from an oligo pool, cloning them into the transposon-containing plasmid, and transforming the *E. coli* mating strain (2-3 million CFUs). Tri-parental conjugation of the library donor with a Tn7-transposase donor and the PAO1 or PA14 recipient yielded 1-2 million transconjugants, stably inserting the CRISPRi system at the chromosomal attTn7 site downstream of *glmS* □□. Libraries were stored in LB + 15% glycerol at -80°C (PA14: sJMP10551 and PAO1: sJMP10587).

For the PA14 CRISPRi analysis, the library was thawed from -80°C into 50 ml at OD □□□= 0.03. The library was then grown without induction until OD □□□= 0.2, after which it was subcultured 1:10 and grown overnight with induction present. It was next diluted to OD □□□= 0.2 with inducer present and grown until OD □□□reached 0.4. Phages were introduced at an MOI of about 5 for phiKZ. No phage control was included. Infection was monitored over time, and as soon as the onset of a crash was seen, about 600 μl of bacteria were collected. Cultures were then divided into 2, rinsed once with PBS, and frozen immediately on dry ice. Pellets were stored at -20°C.

Genomic DNA was extracted with a Qiagen kit as described previously^57^. Guides were amplified and indexed by PCR, sequenced on a NovaSeq at the UCSF CAT, and analyzed with heuristicount.py followed by an R script to plot shifts in guide abundance ^58^.

### Motility assays

Twitching motility. Single colonies were stab-inoculated through a 1.5% LB agar plate to the plate–dish interface and incubated at 37 °C for 24 hr. Agar was removed, and the twitch zone at the plastic interface was stained with 0.1% crystal violet for 5 min, rinsed, and the zone diameter measured. Values are reported relative to WT PAO1 from the same plate.

Swimming motility. Single colonies were inoculated into the center of 0.3% LB agar plates and incubated at 37 °C for 24 hr, after which the diameter of the swim zone was measured. All motility assays were performed in biological duplicates.

### Minimum inhibitory concentration (MIC) determination

MICs were determined by broth microdilution following CLSI guidelines ^59^. Two-fold serial dilutions of ceftazidime, ciprofloxacin, and erythromycin were prepared in LB in 96-well plates. Each well was inoculated with approximately 5 × 10 □CFU mL⁻¹ from a fresh exponential-phase culture, and plates were incubated at 37 °C for 12 hr without shaking. The MIC was recorded as the lowest antibiotic concentration with no visible growth, confirmed by OD□□□ < 0.1. Assays were performed in biological duplicates; where replicates differed, the mean value is reported. Fold changes are expressed as log₂(MIC_mutant / MIC_WT) relative to the laboratory WT PAO1 assayed in parallel.

### Whole genome sequencing

Genomic DNA was extracted from overnight cultures using Zymo genomic DNA clean and concentrator kits and sequenced via Plasmidsaurus standard bacterial genome sequencing services. Reads were aligned to the PAO1 reference genome (NC_002516.2). Variants were called with breseq ^60^ using default parameters and filtered against the parental laboratory WT PAO1 sequenced in parallel, such that only mutations arising during selection are reported. For evolved populations, the frequency of each variant is reported as the percentage of reads carrying the alternate allele.

## Key Reagents

### Bacterial strains

*P. aeruginosa* PAO1, wild type (laboratory WT)

*P. aeruginosa* PA14, wild type

*P. aeruginosa* PAO1 Δ*pilA* (clean deletion) — Engel lab

*P. aeruginosa* PAO1 Δ*wzz2*

*P. aeruginosa* PAO1 Δ*fliC*; Δ*fliC* + WT *fliC*; Δ*fliC* + chimeric *fliC* (PAK domain swaps) — Sundberg lab (Nedeljković et al., 2023)

*P. aeruginosa* PAO1 RND efflux pump deletion strains lacking *oprM* alone or in combination with *oprJ*, *oprN*, *mexAB*, *mexCD*, *mexEF*, *mexXY* and *mexJKL* (three strains) — Zgurskaya lab (Adamiak et al., 2021)

*P. aeruginosa* PAO1 OMKO1-resistant isolates OR1–OR20 — this study

*P. aeruginosa* PA14 pooled mariner transposon insertion library (∼200,000 mutants) — Gross lab

*P. aeruginosa* PA14 genome-scale CRISPRi library, sJMP10551 — Peters lab

*P. aeruginosa* PAO1 genome-scale CRISPRi library, sJMP10587 — Peters lab

*E. coli* Mobile-CRISPRi library donor and Tn7 transposase helper strains — Peters lab

*E. coli* DH5α (cloning host)

*E. coli* SM10λpir carrying pBTK3039 (transposon conjugal donor) — Goodman et al., 2004

### Phages

phiKZ

OMKO1

KTN4

PA5Oct

phiKZ gp54-mNeonGreen (fluorescently tagged nuclear shell protein)

PB-1 M6

JBD30

PaMx35

### Plasmids

pHERD30T (arabinose-inducible expression vector, empty) pHERD30T-*oprM*

pHERD30T-*mexAB*-*oprM*

pHERD30T-*xcpV* (WT)

pHERD30T-*groEL* (WT)

pHERD30T-*fliR* (WT)

pHERD30T-*flhA* (WT)

pHERD30T-*fliC* (WT and PAK chimeric variants) — Sundberg lab (Nedeljković et al., 2023)

pBTK3039, mariner C9 mini-transposon suicide delivery vector (ori R6K, oriT RK2, bla, *aacC1*) — Goodman et al., 2004

Mobile-CRISPRi Tn7 delivery plasmid (constitutive sgRNA, IPTG-inducible dCas9, sfGFP reporter) — Peters lab (Banta et al., 2020)

Tn7 transposase helper plasmid — Peters lab

### Chemicals

Gentamicin (50 µg mL⁻¹ for *P. aeruginosa*; 15 µg mL⁻¹ for *E. coli*)

Ampicillin (pBTK3039 selection)

Ceftazidime (MIC determination)

Ciprofloxacin (MIC determination)

Erythromycin (MIC determination)

L-arabinose (0.1%, pHERD30T induction)

IPTG (1 mM, CRISPRi dCas9 induction)

Magnesium sulfate (MgSO₄, 10 mM, phage assays)

Chloroform (5% v/v, lysate preparation)

Crystal violet (0.1%, twitching motility staining)

DAPI (1 µg mL⁻¹, DNA stain)

Glycerol (15%, library storage)

Lysogeny broth (LB) and LB agar; VBMM agar; SM buffer; PBS

## Lead Contact

Further information and requests for resources and reagents should be directed to and will be fulfilled by the lead contact, Joseph Bondy-Denomy.

## Resource Availability

All unique bacterial strains, phages, and plasmids generated in this study are available from the lead contact without restriction.

## Acknowledgements

The authors thank all the members of the Bondy-Denomy lab for helpful discussion and feedback. We particularly thank Helen Zgurskaya’s lab at the University of Oklahoma for providing efflux-pump knockout *Pseudomonas* strains, as well as Eric Sundberg’s lab at Emory University for providing *fliC* overexpression strains. This work was supported by the National Institutes of Health (NIAID R01 AI171041 and R01 AI167412 to J.B.D.). S.M is supported by the National Institute of General Medical Sciences Medical Scientist Training Program, grant T32GM141323 (S.M.).

## Author Contributions

Conceptualization, S.M. and J.B.D.; methodology, S.M., J.B.D. ; investigation, S.M., W.X.Y., L.Y., A.C., A.B.; supervision, J.B.D., J.P. ; formal analysis and visualization, S.M., A.C., W.X.Y.

---

**Supplementary figure 1.**
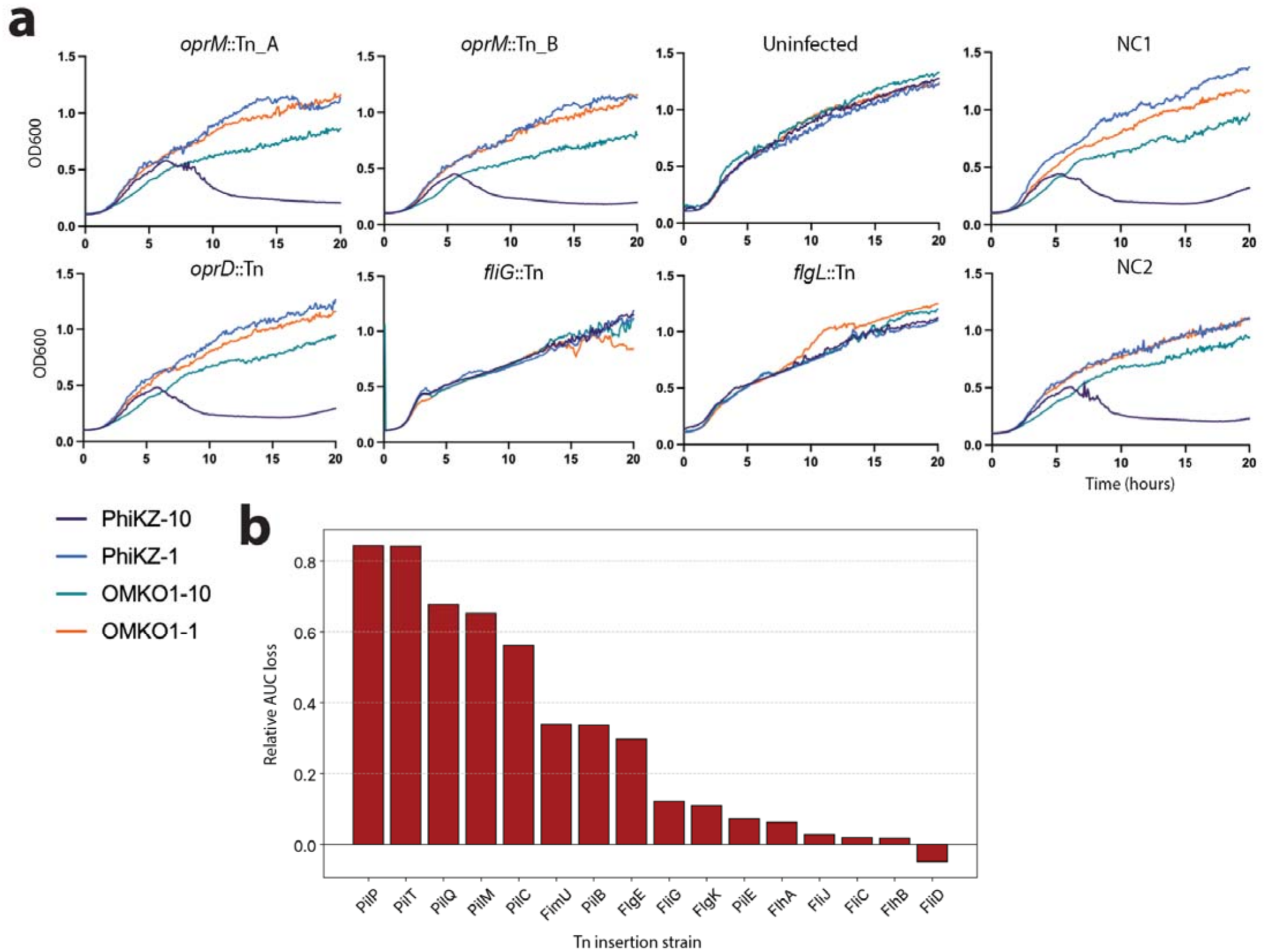
a. PA14 Tn mutants infected with OMKO1 or phiKZ at various MOIs demonstrate that flagellar components are essential for phage replication and knockdown restores bacterial replication to uninfected levels. Deletions in efflux pump proteins, however, such as OprM and OprD, retain phage sensitivity at levels similar to non-targeting controls from the same PA14 Tn array. b. Knockdown of a panel of Type IV pilus and flagellar genes and their effect on phage replication, as represented by growth relative to uninfected liquid cultures.

**Supplementary figure 2.**
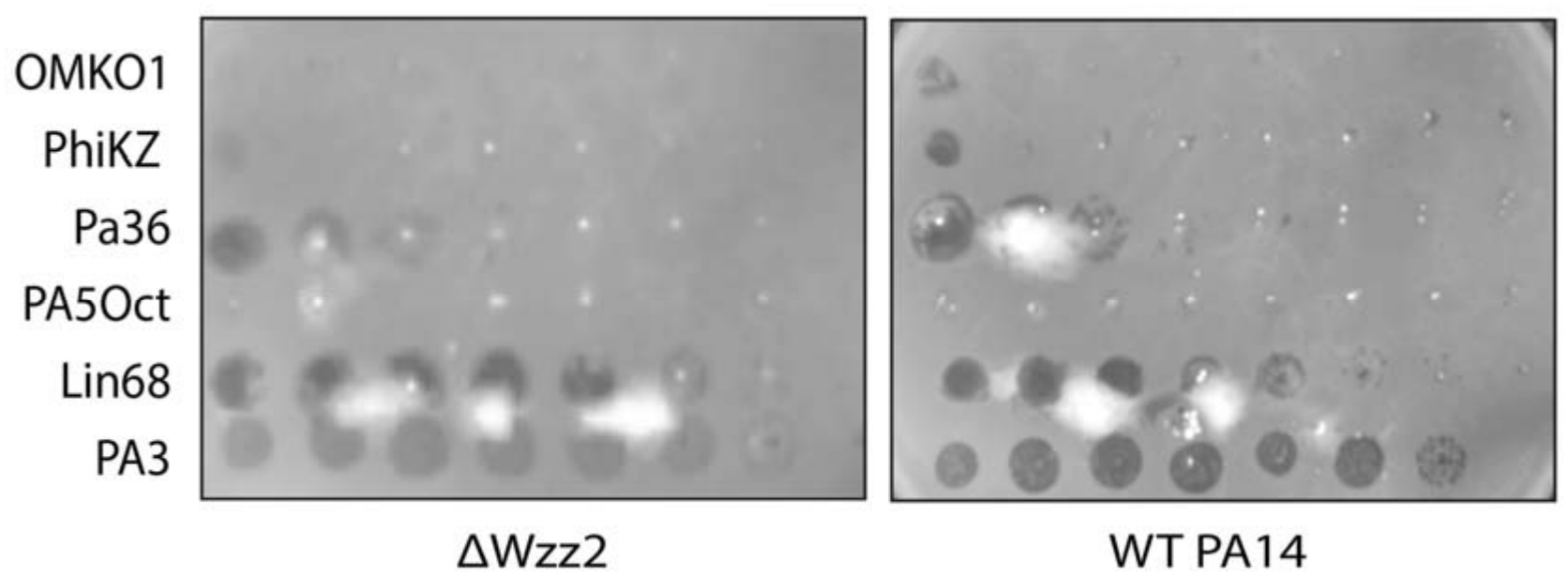
Deletion of *wzz2*, which is responsible for regulating O-antigen chain length, results in loss of phiKZ and OMKO1 plaquing suggesting that components of O-antigen in the lipopolysaccharide may serve as an important secondary receptor for entry.

**Supplementary figure 3.**
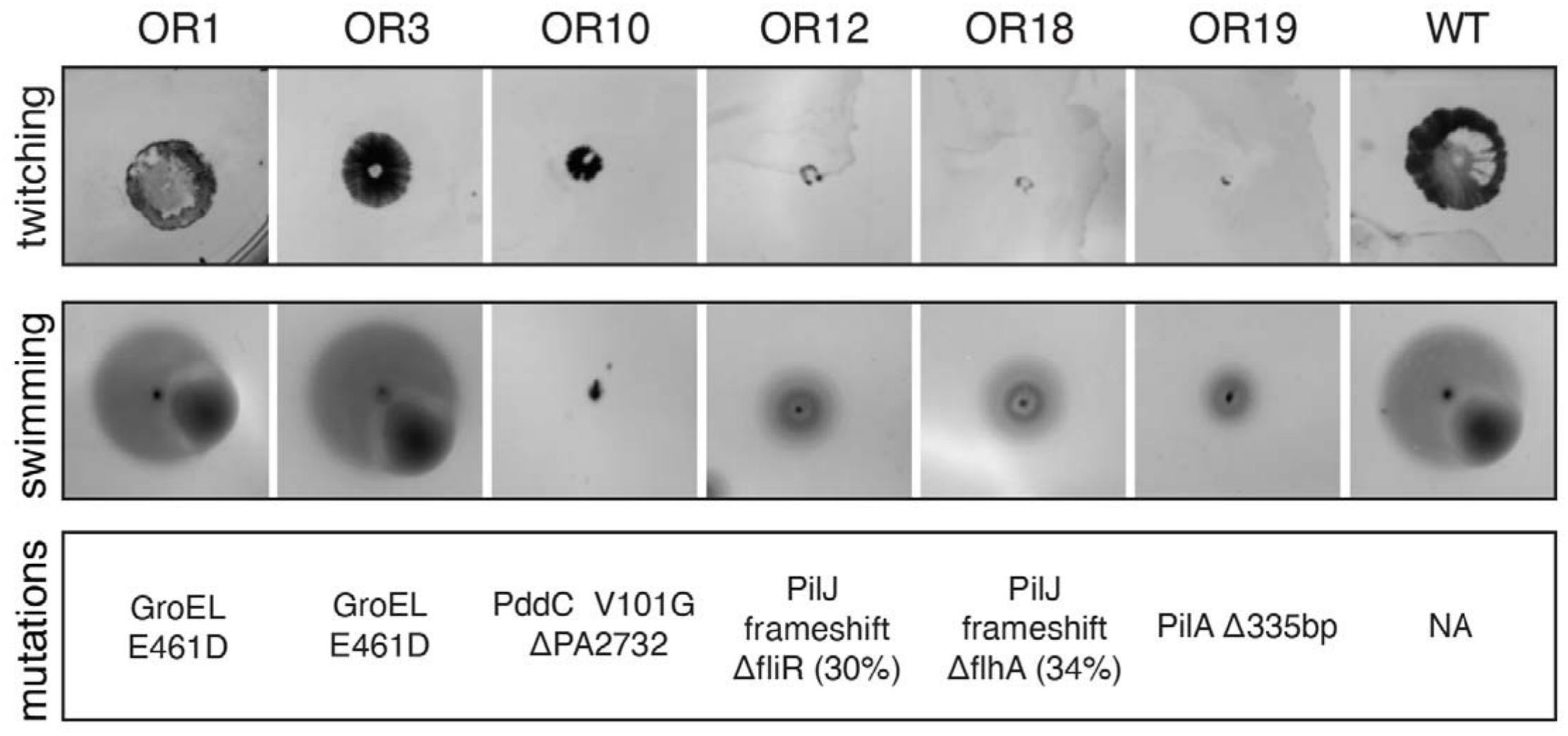
Twitching and swimming motility assay results for WT PAO1 as well as the six OR strains to measure pilus and flagellar function, respectively. Whole genome sequencing was also performed on each resistant strain to identify mutations that are likely causal for the phage resistance phenotype.

**Supplementary figure 4.**
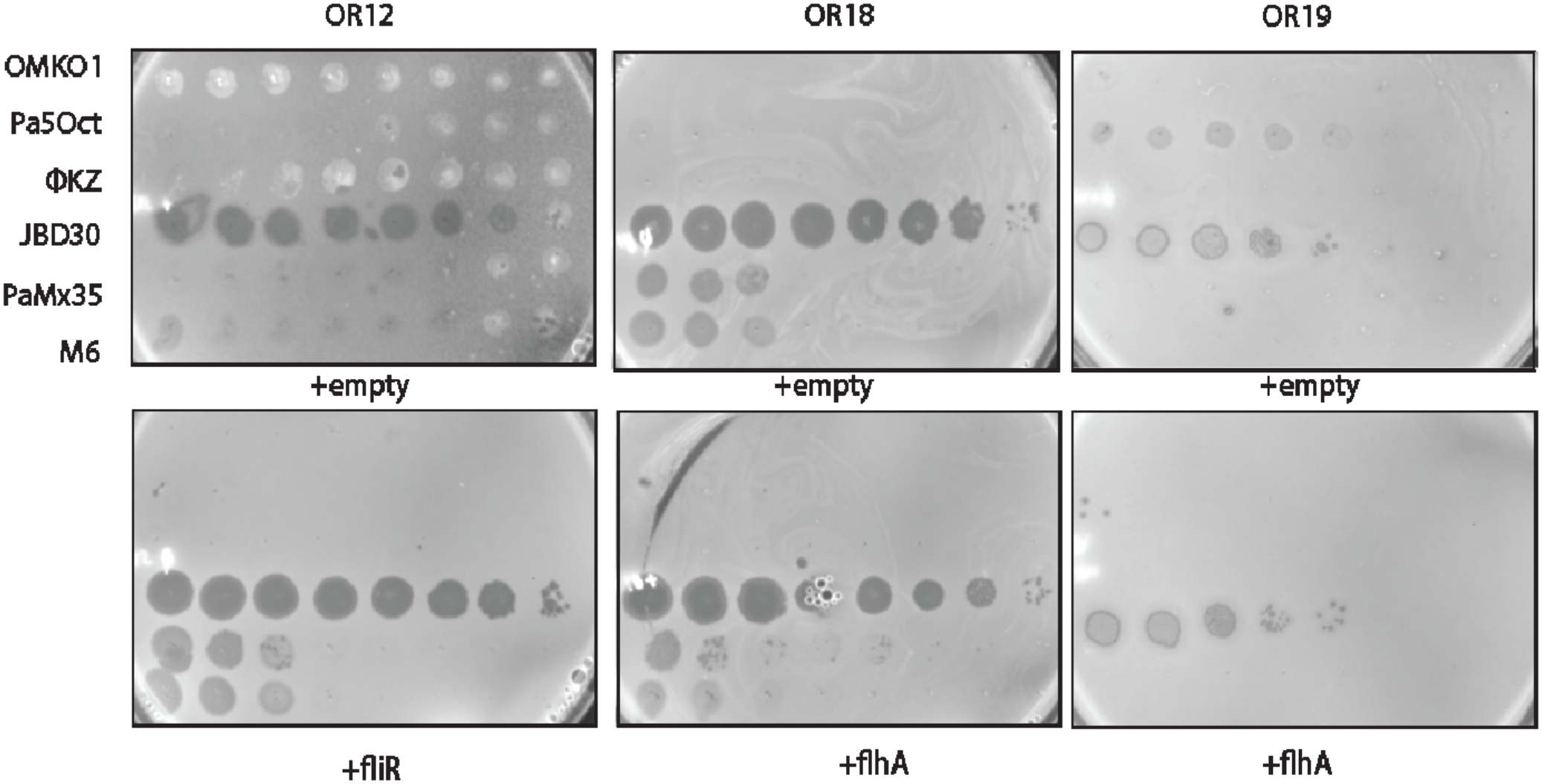
Complementation assays with the WT flagellar proteins that were partially mutated in strains OR12, OR18, and OR19 did not restore jumbo phage plaquing, suggesting that resistance was more likely due to disruption of the pilus machinery or some combination of both type IV pilus and flagellum.

**Supplementary figure 5.**
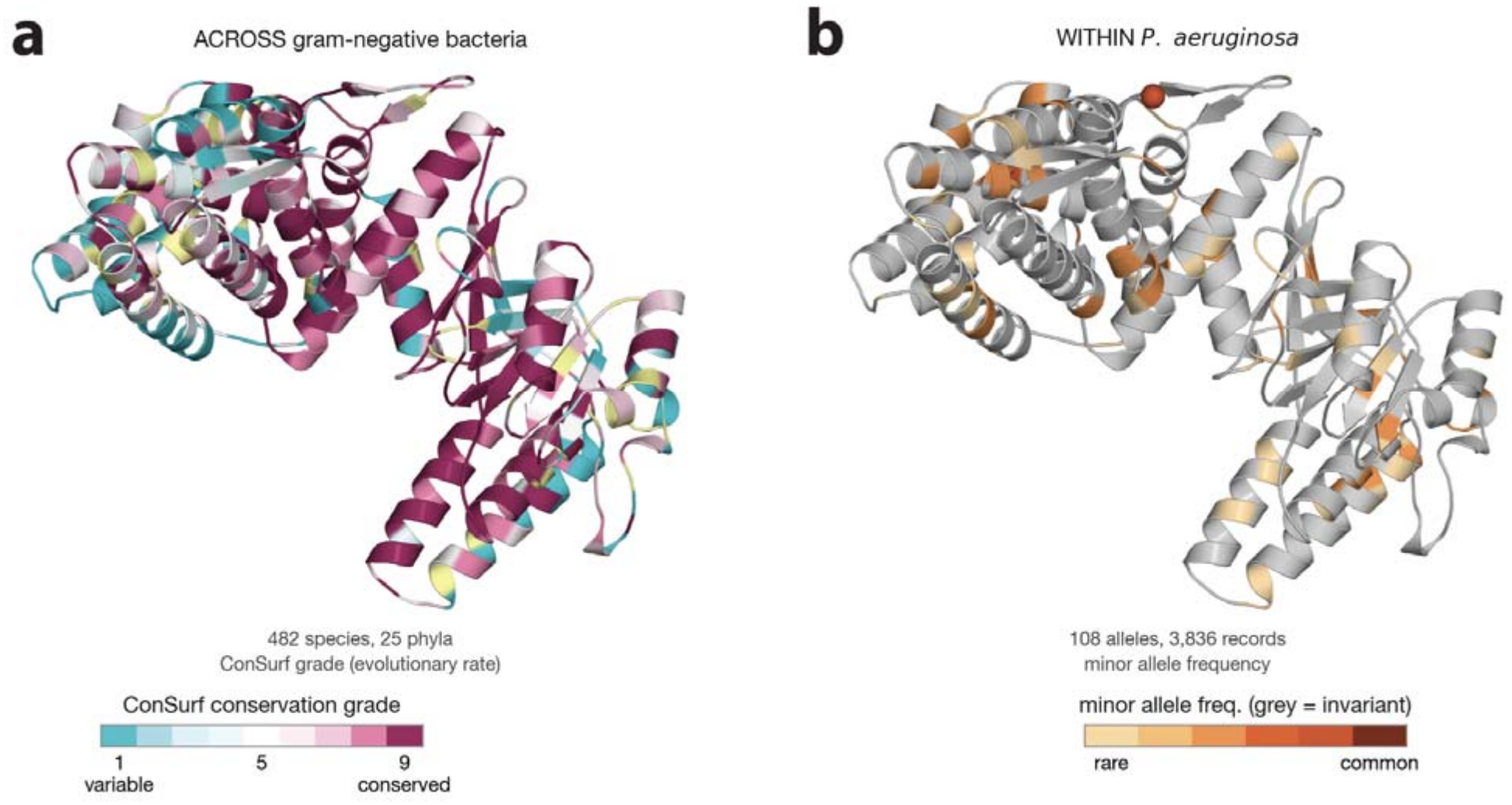
a. GroEL contains a conserved c-terminal domain that is preserved across the gram-negative bacterial phylogeny, which suggests that non-*Pseudomonas* jumbo phages may also depend on this chaperone for replication. b. GroEL chaperonin is highly conserved across *P. aeruginosa* variants, with variation identified only at a handful of positions. While this may suggest that it is an ideal host protein for phages to depend on (under mutational constraint), our work demonstrates that specific variants that suppress phage replication yet support host functions are possible and accessible under selection.

## References

1. Mendoza, S.D., Nieweglowska, E.S., Govindarajan, S., Leon, L.M., Berry, J.D., Tiwari, A., Chaikeeratisak, V., Pogliano, J., Agard, D.A., and Bondy-Denomy, J. (2020). A bacteriophage nucleus-like compartment shields DNA from CRISPR nucleases. Nature 577, 244–248.

2. Birkholz, E.A., Armbruster, E.G., and Pogliano, J. (2025). The biology of nucleus-forming jumbo phages. Annu. Rev. Genet. 59, 51–68.

3. Mozumdar, D., Fossati, A., Stevenson, E., Guan, J., Nieweglowska, E., Rao, S., Agard, D., Swaney, D.L., and Bondy-Denomy, J. (2024). Characterization of a lipid-based jumbo phage compartment as a hub for early phage infection. Cell Host Microbe 32, 1050–1058.e7.

4. Antonova, D., Nichiporenko, A., Sobinina, M., Wang, Y., Vishnyakov, I.E., Moiseenko, A., Kurdyumova, I., Chesnokov, Y.M., Stepanchikova, E., Bourkaltseva, M., et al. (2024). Genomic transfer via membrane vesicle: a strategy of giant phage phiKZ for early infection. J. Virol. 98, e0020524.

5. Armbruster, E.G., Rani, P., Lee, J., Klusch, N., Hutchings, J., Hoffman, L.Y., Buschkaemper, H., Enustun, E., Adler, B.A., Inlow, K., et al. (2025). Sequential membrane- and protein-bound organelles compartmentalize genomes during phage infection. Cell Host Microbe 33, 484–497.e6.

6. Chaikeeratisak, V., Nguyen, K., Khanna, K., Brilot, A.F., Erb, M.L., Coker, J.K.C., Vavilina, A., Newton, G.L., Buschauer, R., Pogliano, K., et al. (2017). Assembly of a nucleus-like structure during viral replication in bacteria. Science 355, 194–197.

7. Chaikeeratisak, V., Nguyen, K., Egan, M.E., Erb, M.L., Vavilina, A., and Pogliano, J. (2017). The Phage Nucleus and Tubulin Spindle Are Conserved among Large Pseudomonas Phages. Cell Rep. 20, 1563–1571.

8. Krylov, V., Bourkaltseva, M., Pleteneva, E., Shaburova, O., Krylov, S., Karaulov, A., Zhavoronok, S., Svitich, O., and Zverev, V. (2021). Phage phiKZ-the first of giants. Viruses 13, 149.

9. Chan, B.K., Sistrom, M., Wertz, J.E., Kortright, K.E., Narayan, D., and Turner, P.E. (2016). Phage selection restores antibiotic sensitivity in MDR Pseudomonas aeruginosa. Sci. Rep. 6, 26717.

10. Lorusso, A.B., Carrara, J.A., Barroso, C.D.N., Tuon, F.F., and Faoro, H. (2022). Role of Efflux Pumps on Antimicrobial Resistance in Pseudomonas aeruginosa. Int. J. Mol. Sci. 23, 15779.

11. Kim, M.K., Chen, Q., Echterhof, A., Pennetzdorfer, N., McBride, R.C., Banaei, N., Burgener, E.B., Milla, C.E., and Bollyky, P.L. (2024). A blueprint for broadly effective bacteriophage-antibiotic cocktails against bacterial infections. Nat. Commun. 15, 9987.

12. Chan, B.K., Turner, P.E., Kim, S., Mojibian, H.R., Elefteriades, J.A., and Narayan, D. (2018). Phage treatment of an aortic graft infected with Pseudomonas aeruginosa. Evol. Med. Public Health 2018, 60–66.

13. Chan, B.K., Stanley, G.L., Kortright, K.E., Vill, A.C., Modak, M., Ott, I.M., Sun, Y., Würstle, S., Grun, C.N., Kazmierczak, B.I., et al. (2025). Personalized inhaled bacteriophage therapy for treatment of multidrug-resistant Pseudomonas aeruginosa in cystic fibrosis. Nat. Med. 31, 1494–1501.

14. Kortright, K.E., Chan, B.K., Evans, B.R., and Turner, P.E. (2022). Arms race and fluctuating selection dynamics in Pseudomonas aeruginosa bacteria coevolving with phage OMKO1. J. Evol. Biol. 35, 1475–1487.

15. Gurney, J., Pradier, L., Griffin, J.S., Gougat-Barbera, C., Chan, B.K., Turner, P.E., Kaltz, O., and Hochberg, M.E. (2020). Phage steering of antibiotic-resistance evolution in the bacterial pathogen, Pseudomonas aeruginosa. Evol. Med. Public Health 2020, 148–157.

16. Chaikeeratisak, V., Birkholz, E.A., and Pogliano, J. (2021). The Phage Nucleus and PhuZ spindle: Defining features of the subcellular organization and speciation of nucleus-forming jumbo phages. Front. Microbiol. 12, 641317.

17. Erb, M.L., Kraemer, J.A., Coker, J.K.C., Chaikeeratisak, V., Nonejuie, P., Agard, D.A., and Pogliano, J. (2014). A bacteriophage tubulin harnesses dynamic instability to center DNA in infected cells. Elife 3, e03197.

18. Harding, K.R., Malone, L.M., Kyte, N.A.P., Jackson, S.A., Smith, L.M., and Fineran, P.C. (2025). Genome-wide identification of bacterial genes contributing to nucleus-forming jumbo phage infection. Nucleic Acids Res. 53, gkae1194.

19. Ranta, K., Skurnik, M., and Kiljunen, S. (2025). Isolation and characterization of fMGyn-Pae01, a phiKZ-like jumbo phage infecting Pseudomonas aeruginosa. Virol. J. 22, 55.

20. Müller, D.M., Pourtois, J.D., Kim, M.K., Targ, B., Burgener, E.B., Milla, C., Hajfathalian, M., Selvakumar, H., Berry, J., Hopkins, M., et al. (2024). Bacterial Receptors but Not Anti-Phage Defense Mechanisms Determine Host Range for a Pair of Pseudomonas aeruginosa Lytic Phages. Microbiology.

21. Olszak, T., Danis-Wlodarczyk, K., Arabski, M., Gula, G., Maciejewska, B., Wasik, S., Lood, C., Higgins, G., Harvey, B.J., Lavigne, R., et al. (2019). Pseudomonas aeruginosa PA5oct jumbo phage impacts planktonic and biofilm population and reduces its host virulence. Viruses 11, E1089.

22. Danis-Wlodarczyk, K., Vandenheuvel, D., Jang, H.B., Briers, Y., Olszak, T., Arabski, M., Wasik, S., Drabik, M., Higgins, G., Tyrrell, J., et al. (2016). A proposed integrated approach for the preclinical evaluation of phage therapy in Pseudomonas infections. Sci. Rep. 6, 28115.

23. Mikkelsen, H., McMullan, R., and Filloux, A. (2011). The Pseudomonas aeruginosa reference strain PA14 displays increased virulence due to a mutation in ladS. PLoS One 6, e29113.

24. Yuping, L., Guan, L., Becher, I., Makarova, K.S., Cao, X., Hareendranath, S., Guan, J., Stein, F., Yang, S., Boergel, A., et al. (2025). Jumbo phage killer immune system targets early infection of nucleus-forming phages. Cell 188, 2127–2140.e21.

25. Lam, J.S., Taylor, V.L., Islam, S.T., Hao, Y., and Kocíncová, D. (2011). Genetic and Functional Diversity of Pseudomonas aeruginosa Lipopolysaccharide. Front. Microbiol. 2, 118.

26. Kneidinger, B., Marolda, C., Graninger, M., Zamyatina, A., McArthur, F., Kosma, P., Valvano, M.A., and Messner, P. (2002). Biosynthesis pathway of ADP-L-glycero-beta-D-manno-heptose in Escherichia coli. J. Bacteriol. 184, 363–369.

27. Huszczynski, S.M., Coumoundouros, C., Pham, P., Lam, J.S., and Khursigara, C.M. (2019). Unique regions of the polysaccharide copolymerase Wzz2 from Pseudomonas aeruginosa are essential for O-specific antigen chain length control. J. Bacteriol. 201, e00165–19.

28. Yee, W.-X., Banta, A.B., Ward, R.D., Musunuri, S., Liu, M., Huiting, E., Gordeeva, J., Letham, S.C., Bharat, T.A.M., Peters, J.M., et al. (2026). Intracellular defenses and receptor masking both limit the success of a clinical Pseudomonas aeruginosa phage family. Cell Host Microbe, S1931–S3128(26)00445–2.

29. Adamiak, J.W., Jhawar, V., Bonifay, V., Chandler, C.E., Leus, I.V., Ernst, R.K., Schweizer, H.P., and Zgurskaya, H.I. (2021). Loss of RND-type multidrug efflux pumps triggers iron starvation and lipid A modifications in Pseudomonas aeruginosa. Antimicrob. Agents Chemother. 65, e0059221.

30. Nordstrom, H.R., Evans, D.R., Finney, A.G., Westbrook, K.J., Zamora, P.F., Hofstaedter, C.E., Yassin, M.H., Pradhan, A., Iovleva, A., Ernst, R.K., et al. (2022). Genomic characterization of lytic bacteriophages targeting genetically diverse Pseudomonas aeruginosa clinical isolates. iScience 25, 104372.

31. Bradley, D.E., and Pitt, T.L. (1974). Pilus-dependence of four Pseudomonas aeruginosa bacteriophages with non-contractile tails. J. Gen. Virol. 24, 1–15.

32. Nedeljković, M., Kreutzberger, M.A.B., Postel, S., Bonsor, D., Xing, Y., Jacob, N., Schuler, W.J., Egelman, E.H., and Sundberg, E.J. (2023). An unbroken network of interactions connecting flagellin domains is required for motility in viscous environments. PLoS Pathog. 19, e1010979.

33. Zhang, Y., Faucher, F., Zhang, W., Wang, S., Neville, N., Poole, K., Zheng, J., and Jia, Z. (2018). Structure-guided disruption of the pseudopilus tip complex inhibits the Type II secretion in Pseudomonas aeruginosa. PLoS Pathog. 14, e1007343.

34. Nunn, D.N., and Lory, S. (1991). Product of the Pseudomonas aeruginosa gene pilD is a prepilin leader peptidase. Proc. Natl. Acad. Sci. U. S. A. 88, 3281–3285.

35. Georgopoulos, C.P., Hendrix, R.W., Casjens, S.R., and Kaiser, A.D. (1973). Host participation in bacteriophage lambda head assembly. J. Mol. Biol. 76, 45–60.

36. van der Vies, S.M., Gatenby, A.A., and Georgopoulos, C. (1994). Bacteriophage T4 encodes a co-chaperonin that can substitute for Escherichia coli GroES in protein folding. Nature 368, 654–656.

37. Chaikeeratisak, V., Khanna, K., Nguyen, K.T., Egan, M.E., Enustun, E., Armbruster, E., Lee, J., Pogliano, K., Villa, E., and Pogliano, J. (2022). Subcellular organization of viral particles during maturation of nucleus-forming jumbo phage. Sci. Adv. 8, eabj9670.

38. Masuda, N., Sakagawa, E., Ohya, S., Gotoh, N., Tsujimoto, H., and Nishino, T. (2000). Substrate specificities of MexAB-OprM, MexCD-OprJ, and MexXY-oprM efflux pumps in Pseudomonas aeruginosa. Antimicrob. Agents Chemother. 44, 3322–3327.

39. Li, X.Z., Nikaido, H., and Poole, K. (1995). Role of mexA-mexB-oprM in antibiotic efflux in Pseudomonas aeruginosa. Antimicrob. Agents Chemother. 39, 1948–1953.

40. O’Toole, G.A., and Kolter, R. (1998). Flagellar and twitching motility are necessary for Pseudomonas aeruginosa biofilm development. Mol. Microbiol. 30, 295–304.

41. Burrows, L.L. (2012). Pseudomonas aeruginosa twitching motility: type IV pili in action. Annu. Rev. Microbiol. 66, 493–520.

42. Sewell, B.T., Best, R.B., Chen, S., Roseman, A.M., Farr, G.W., Horwich, A.L., and Saibil, H.R. (2004). A mutant chaperonin with rearranged inter-ring electrostatic contacts and temperature-sensitive dissociation. Nat. Struct. Mol. Biol. 11, 1128–1133.

43. Schindelin, J., Arganda-Carreras, I., Frise, E., Kaynig, V., Longair, M., Pietzsch, T., Preibisch, S., Rueden, C., Saalfeld, S., Schmid, B., et al. (2012). Fiji: an open-source platform for biological-image analysis. Nat. Methods 9, 676–682.

44. Abramson, J., Adler, J., Dunger, J., Evans, R., Green, T., Pritzel, A., Ronneberger, O., Willmore, L., Ballard, A.J., Bambrick, J., et al. (2024). Accurate structure prediction of biomolecular interactions with AlphaFold 3. Nature 630, 493–500.

45. Delano, W. (2002). The PyMOL Molecular Graphics System. https://www.semanticscholar.org/paper/The-PyMOL-Molecular-Graphics-System-Delano/45b98fcf47aa90099d3c921f68c3404af98d7b56.

46. Sievers, F., and Higgins, D.G. (2018). Clustal Omega for making accurate alignments of many protein sequences: Clustal Omega for Many Protein Sequences. Protein Sci. 27, 135–145.

47. Goodman, A.L., Kulasekara, B., Rietsch, A., Boyd, D., Smith, R.S., and Lory, S. (2004). A signaling network reciprocally regulates genes associated with acute infection and chronic persistence in Pseudomonas aeruginosa. Dev. Cell 7, 745–754.

48. Martin, M. (2011). Cutadapt removes adapter sequences from high-throughput sequencing reads. EMBnet J. 17, 10.

49. Langmead, B., and Salzberg, S.L. (2012). Fast gapped-read alignment with Bowtie 2. Nat. Methods 9, 357–359.

50. Liberati, N.T., Urbach, J.M., Miyata, S., Lee, D.G., Drenkard, E., Wu, G., Villanueva, J., Wei, T., and Ausubel, F.M. (2006). An ordered, nonredundant library of Pseudomonas aeruginosa strain PA14 transposon insertion mutants. Proc. Natl. Acad. Sci. U. S. A. 103, 2833–2838.

51. Qu, J., Prasad, N.K., Yu, M.A., Chen, S., Lyden, A., Herrera, N., Silvis, M.R., Crawford, E., Looney, M.R., Peters, J.M., et al. (2019). Modulating pathogenesis with Mobile-CRISPRi. J. Bacteriol. 201, e00304–e00319.

52. Peters, J.M., Koo, B.-M., Patino, R., Heussler, G.E., Hearne, C.C., Qu, J., Inclan, Y.F., Hawkins, J.S., Lu, C.H.S., Silvis, M.R., et al. (2019). Enabling genetic analysis of diverse bacteria with Mobile-CRISPRi. Nat. Microbiol. 4, 244–250.

53. Banta, A.B., Ward, R.D., Tran, J.S., Bacon, E.E., and Peters, J.M. (2020). Programmable gene knockdown in diverse bacteria using Mobile-CRISPRi. Curr. Protoc. Microbiol. 59, e130.

54. Banta, A.B., Enright, A.L., Siletti, C., and Peters, J.M. (2020). A high-efficacy CRISPR interference system for gene function discovery in Zymomonas mobilis. Appl. Environ. Microbiol. 86, e01621–20.

55. Hawkins, J.S., Silvis, M.R., Koo, B.-M., Peters, J.M., Osadnik, H., Jost, M., Hearne, C.C., Weissman, J.S., Todor, H., and Gross, C.A. (2020). Mismatch-CRISPRi Reveals the Co-varying Expression-Fitness Relationships of Essential Genes in Escherichia coli and Bacillus subtilis. Cell Syst. 11, 523–535.e9.

56. Poulsen, B.E., Yang, R., Clatworthy, A.E., White, T., Osmulski, S.J., Li, L., Penaranda, C., Lander, E.S., Shoresh, N., and Hung, D.T. (2019). Defining the core essential genome of Pseudomonas aeruginosa. Proc. Natl. Acad. Sci. U. S. A. 116, 10072–10080.

57. Ward, R.D., Tran, J.S., Banta, A.B., Bacon, E.E., Rose, W.E., and Peters, J.M. (2024). Essential gene knockdowns reveal genetic vulnerabilities and antibiotic sensitivities in Acinetobacter baumannii. MBio 15, e0205123.

58. Ward, R.D., and Ward, R. barcoder: Computational tools for barcoded genomics (Github).

59. Zimmer, B.L., Carpenter PhD CIC CEM, D., German Esparza, Ms., D(abmm), K.A.P., Amelia Bhatnagar, M.P.H., Andrea L. Ferrell, M., Mt(ascp), L.F.S., Michael D. Huband, B.S., Antonieta Jiménez-Pearson, M.H.A., Kircher MS MT(ASCP), S., et al. Methods for Dilution Antimicrobial Susceptibility Tests for Bacteria That Grow Aerobically. https://clsi.org/shop/standards/m07/.

60. Deatherage, D.E., and Barrick, J.E. (2014). Identification of mutations in laboratory-evolved microbes from next-generation sequencing data using breseq. Methods Mol. Biol. 1151, 165–188.

